# Dryland biocrusts buffer salinization effects on physicochemical soil properties but not on bacterial communities

**DOI:** 10.64898/2026.12.08.772360

**Authors:** P. de los Reyes-Rodríguez, B. Roncero-Ramos

## Abstract

Soil salinization, one of the main causes of land degradation, is increasing because of natural causes and human activities. Biocrusts are topsoil communities of photoautotrophs and heterotrophs that play key roles in these regions providing multiple ecosystem functions. They are stress-resistant but also sensitive to global change. However, the effect of an increasing salinization on biocrusts has not been studied in depth. This research aims to understand how an artificial increase of soil salinity would affect two biocrust types of a semiarid region. Bare soil, incipient and developed biocrusts samples were subjected to two treatments consisting on an irrigation with distilled water or a saline solution during three weeks. Electrical conductivity and pH were monitored weakly, as well as chlorophyll, carotenoids and scytonemin concentration. Biocrusts showed a buffering effect on electrical conductivity, while photosynthetic pigments were not significantly affected. The sequencing of bacterial communities of developed biocrusts at the end of the experiment showed that their diversity would be affected by salinization and pointed out salt-resistant taxa that would increase their abundance. This study shows that salinization affects biocrusts which could influence dryland ecosystem functions. However, this needs to be further studied with longer essays and more accurate analyses.

## 1. Introduction

Drylands cover around 40% of the Earth’s surface and host more than one third of the world’s population [1]. In these regions, characterized by water scarcity, the uppermost centimeter of soil surfaces in the interplant spaces are covered by biological soil crusts or biocrusts. These communities are composed by cyanobacteria, lichens, mosses, fungi, heterotrophic bacteria or archaea, among others, and closely associated to soil particles [2]. Biocrusts play crucial roles in dryland ecosystems by reducing erosion, increasing soil stability and fertility through carbon and nitrogen fixation [3, 4]. They also influence hydrological processes, such as infiltration, run-off or sediment production [5], and constitute biodiversity hotspots. In spite of their capacity to colonize extreme environments and withstand harsh environmental stresses, these communities are sensitive to climate change and land-use intensification. In fact, it is expected that the actual world biocrust cover will undergo a decrease of 27-39% by 2070 [6] due to Global change, having important consequences for dryland ecosystems. Thus, biocrusts need to be protected from degradation and restored, which is in accordance with the declaration of the Decade of Ecosystem Restoration of the UN. But to achieve this goal, we must understand how climate change and land degradation influence biocrusts. Until now, several studies have analyze the different drivers influencing biocrusts coverage, diversity or composition, such as an altered climate or land-degradation [7,8]. However, the effect of soil salinization, one of the most widespread causes of land degradation in drylands, is still understudied.

The global coverage of salt-affected soils is increasing and estimated to be about 1 billion ha [9]. Soil salinization is caused by the accumulation of soluble salts in soils due to natural or anthropogenic causes [10], such as weathering, salt deposition by rainfalls, dust and sediments, over-use of fertilizers, the water table rise or an evapotranspiration increase [11]. Drylands are highly threatened by soil salinization due to their severe water deficit and high evaporation rate [12]. Some of the consequences of soil salinization are an increase of soil pH [13], erosion due to a decrease of soil particle aggregation [11], changes in soil hydrology [14] and nutrients content [13]. There are also studies analyzing the effect on the soil microbiome. It has been shown that salinity is one of the factors that more influences its composition, distribution and diversity [15], in spite of the bacterial resistance mechanisms to salt stress. These mechanisms have been extensively studied on individual microbes in the laboratory, for example, it has been shown that high salinity concentrations produce osmotic stress on biocrust microorganisms, such as cyanobacteria, inducing oxidative damage, against which they activate antioxidative defense systems [16]. To balance the osmotic potential, cyanobacteria and heterotrophic bacteria accumulate osmolytes, export ions outside cells and produce an exopolysaccharide matrix [17, 18]. As a consequence of osmotic stress, the photosynthetic activity decreases [19], and thus also the chlorophyll concentration, which is an indicator of biocrust development [20]. The concentration of carotenoids, which prevent photooxidative damage, decreases when the photosynthesis is affected by stress [21]. Another pigment produced by cyanobacteria under abiotic stress is the scytonemin, an UV-screening pigment, which production might be also induced under salinity stress [21].

In spite of the extensive knowledge on the mechanisms that microorganisms have against osmotic stress, the studies analyzing the influence of salinization on the whole biocrust community are only a few. [13] studied biocrusts on dunes within a natural salinity gradient and showed that soil nutrients and microbial diversity decreased with high salinity. [22] analyzed the characteristics of different biocrust types on saline-alkaline soils, such as community composition and diversity, and soil physicochemical properties. Other studies have described which cyanobacteria and microalgae are present in biocrusts at different successional stages on extreme-saline potash tailing piles [23]. Because it has been shown that biocrusts have a role diminishing some of the negative effects of salinization, such as erosion or hydrological processes [14], researchers are exploring the use of artificial biocrusts on salt-affected soils [24]. However, we still need to understand in depth how salinization might affect biocrusts communities on different soil types and ecosystems.

In this study, we aimed to analyze the effect of increasing soil salinity with time on biocrusts sampled on silty-loam soils in a semiarid drylands. To achieve it, we performed a laboratory experiment with bare soils, incipient and developed biocrusts exposed to an increase in salinity within three weeks. We monitored soil physicochemical properties (soil pH and electrical conductivity (EC)), pigments content (chlorophyll *a*, carotenoids and scytonemin concentration) and the bacterial community of developed biocrusts at the end of the experiment by 16S rRNA gene metabarcoding. We hypothesized that 1) pH and EC would increase with salinity, specially in bare soils, 2) pigment contents would be affected by salt stress with a lower impact on incipient biocrusts, composed by more resistant organisms, and 3) bacterial community composition and diversity of developed biocrusts would change after three weeks under salt stress towards a higher abundance of salt-resistant and incipient bacteria.

## 2. Materials & Methods

### 2.1. Sampling site

Samples were collected at El Cautivo Experimental Site (37°00′38.6″N, 2°26′30.2″W), in the Tabernas Desert, Spain. The Tabernas Desert is located in a depression surrounded by mountain ranges: Filabres, Nevada, Gádor and Alhamilla. This area is characterized by active erosion processes in very short time periods, creating an extensive badlands landscape (Figure S1a) [25]. Summers are long and highly dry, with a mean annual precipitation of 235 mm and mean annual temperature of 17.9 ° C [25]. The climate is semiarid Mediterranean and this region is the most arid in Europe. The soil texture is silty loam (30% sand, 59% silt, and 11% clay) [26]. Other relevant characteristics are a mean soil pH value of 7.6 [3], an electrical conductivity range from 3750 (non-saline soils) to 198000 µS**·**cm^-1^ (extremely saline soils) and an annual potential evapotranspiration of 1500 mm [25]. Vegetation and biocrusts covers depend on the slope, altitude and orientation, being the biocrust cover higher than 50 %.

### 2.2. Sampling protocol

Samples were collected in December 2024, inserting sterile Petri dishes (90 mm diameter and 10 mm of depth) onto dry soil surfaces to get the first centimeter of soil using a sterile spatula. Petri dishes were sealed with Parafilm to prevent external contamination. There was no precipitation during at least three days before the sampling day, therefore soil was completely dry. In total, 18 samples were collected: 6 incipient biocrusts, 6 developed biocrusts and 6 bare soil samples (Figure S1b and S1c). Samples were carefully carried to the laboratory to prevent breaking biocrusts. They were maintained in darkness, room temperature and dryness.

### 2.3 Experimental design

The experiment consisted of two treatments: the saline stress and control treatments (samples were watered weakly with 20 mL of 500 mM NaCl solution or distilled water, respectively). The following abbreviations were used for each sample types and treatments: C, I and D stand for bare soil, incipient and developed biocrusts, respectively, under the control treatment, while CS, IS and DS stand for same sample types but under the saline stress treatment.

Watering was performed drop by drop to avoid breaking the crust. The experiment started on February 2025 and lasted three weeks. Dry samples of each crust were collected in triplicates before the first watering as the initial time point. A DS1923 iButton hygrochron logger (iButton Link Technology) was used to monitor relative humidity and temperature data (Figure S2). After each watering, once samples were completely dry, they were sampled in triplicates. In total, four sampling times were performed. Samples were processed immediately, except for the samples following DNA extraction and sequencing that were frozen at – 20 °C. For these samples, Petri dishes were divided in two, leaving one half only for sequencing samples in order to avoid contamination. During all these procedures, sterile conditions were maintained for an adequate analysis of developed biocrusts bacterial community once the experiment was finished.

### 2.4. Analysis of soil physicochemical properties

The soil physicochemical variables analyzed were pH and EC. 2 g of each sample were transferred to a falcon tube and 10 mL of distilled water were added, followed by vortexing for 5 minutes. After that, samples were left to stand for 30 minutes to avoid turbidity. pH and EC were measured with a multiparameter meter (HANNA HI5521).

### 2.5. Analysis of pigments content

The extraction and determination of pigments was done transferring 1g of samples to a 15 mL falcon tube, which were wrapped with aluminum foil for darkness and, then, 5 mL of acetone (90 %) were added and vortexed for 30 seconds. After 24 hours stored at 4 ° C, samples were centrifuged (Sigma 3K-30) at 5000 g for 5 minutes. Quantification of pigments was done by transferring the supernatant to a quartz cuvette, using 90 % acetone as blank. Then, the absorbance was measured with an UV-visible spectrophotometer (Drawell DU8800DS) at different wavelengths: 384, 490 and 663 nm. Results were corrected with the trichromatic equation [27], and pigment concentrations were calculated using their specific extinction coefficients: 92.6 L**·**g^-1^**·**cm^-1^ for chlorophyll *a*, 112.61 L**·**g^-1^**·**cm^-1^ for scytonemin, and 250 L**·**g^-1^**·**cm^-1^ for carotenoids [28].

### 2.6. DNA Extraction and sequencing

At the end of the experiment, 0.5 g of the developed biocrust samples under both treatments (D and DS) were transferred to sterilized Eppendorf tubes using a sterilized spatula and tweezers. All samples were stored at -20° C until they were sent for DNA extraction and sequencing. DNA was extracted with the BayBiopure Magnetic Stool Nucleic Acid commercial kit (BayBio Inc.). The bacterial V4 hypervariable region of the 16S rRNA gene was amplified using Illumina Sequencing PE250 (50.00 K tags per sample) technology (Novogene, Cambridge, UK) and the primers 515F (GTGCCAGCMGCCGCGGTAA) and 806R (GGACTACHVGGGTWTCTAAT) [29]. All the raw sequence data were submitted to the NCBI Sequence Read Archive (http://www.ncbi.nlm.nih.gov/Traces/sra/) database under the BioProject accession number PRJNA1295197.

### 2.7. Bioinformatics analysis of developed biocrusts

Raw sequencing reads without primers and barcodes were processed using dada2 package (v. 1.26) in R. First, reads quality was checked using FastQC (v. 0.11.5). Afterwards, they were filtered and trimmed as follows: the first 10 nucleotides were filtered on the left, forward and reverse reads were truncated at base pair 214, all reads were filtered with a maximum number of 2 expected errors (*maxEE*), and all reads belonging to the PhiX genome were removed. Amplicon sequence variants (ASVs) were inferred based on an error matrix constructed using default parameters. At this point, paired-end reads were merged with no mismatch allowed, and a required minimum overlap of 12 bp. Chimeras were removed using the command *removeBimeraDenovo*. Taxonomic assignment of the ASVs was performed against the Cyanoseq database (v. 1.3) in addition to SILVA database (v. 138.2).

Finally, samples with less than 1000 reads in total were discarded (*filter_taxa* function, phyloseq package), as well as singletons and ASVs identified as chloroplasts, archaea, eukaryotes and mitochondria at all taxonomic levels (*subset_taxa* function, phyloseq package), and as NA at kingdom level. Finally, bacterial relative abundances were agglomerated by taxa and plotted to analyze the community composition (phyloseq package).

### 2.8. Statistical analysis

For all statistical analyses we used the R software. A Linear Mixed-Effects Model (*lmer* function, lme4 package) was used to test possible differences in physicochemical variables and pigments contents, with treatment, type of biocrust and sampling time as independent variables (predictors), including sample replicate as categorical random factor. This type of model includes the effects of predictors on the dependent variable and the interactions among predictors. Model residuals were checked for normality using the Shapiro test (stats package). Those not-normally distributed were squared root or log transformed. Then, an ANOVA test (stats package) was applied to compare means between groups, followed by an Estimated Marginal Means post-hoc test ( emmeans package) with a Tukey adjust to determine pairwise comparisons.

The alpha and beta-diversity of the bacterial communities found in developed biocrusts at the end of the experiment were analyzed as follows. For alpha-diversity analyses, rarefaction was performed (*rarecurve* function, vegan package). Then, all alpha-diversity indices were obtained (phyloseq package), and, after checking their normal distribution (Shapiro test, stats package), a one-way ANOVA test was applied (*aov* function, stats package) to analyze possible differences between the control and salinity stress treatments.

For beta-diversity analysis, a Redundancy Analysis (RDA) was performed (vegan package) to explore relationships between the community composition and the environmental variables measured. First of all, the relative abundances were standardized by the Hellinger method and collinear variables were checked. The collinear variables found were carotenoids with chlorophyll *a* (positive correlation), and pH with EC (negative correlation). Considering this, the final model selected included the variables EC and scytonemin. Then, we applied the *anova.cca* function (vegan package) to calculate the significance of the RDA, of each variable and axis, with only the model and the variable scytonemin showing significance. Then, the adjusted R-squared of the final model and Variance Inflation Factors (VIF, vegan package) were checked to find again collinearity from final model, which was discarded (VIF values < 10).

## 3. Results

### 3.1 Soil physicochemical properties

At time 0, before the treatment started, pH values were significantly lower (Table S1) in bare soil samples (∼ 7.9; Figure 1a) compared to incipient and developed biocrusts (∼ 8.7; Figure 1a). Average pH values were the same in both treatments for each sample type, except for incipient biocrusts used for the salinity stress treatment (∼ 8.3; Figure 1a). pH values of each sample type under the distilled water treatment did not change significantly with time (Figure 1a; Table S1). When watering with the saline solution, pH values decreased in the three sample types and showed a recovery of initial values at the end of the experiment (Figure 1a). The significantly lowest pH values under the salinity stress treatment were shown at time 1 for control samples (∼ 7.5, CS; Figure 1a) and time 2 for incipient (∼ 7.8, IS; Figure 1a) and developed (∼ 8.1, DS; Figure 1a) biocrusts.

**Figure 1.**
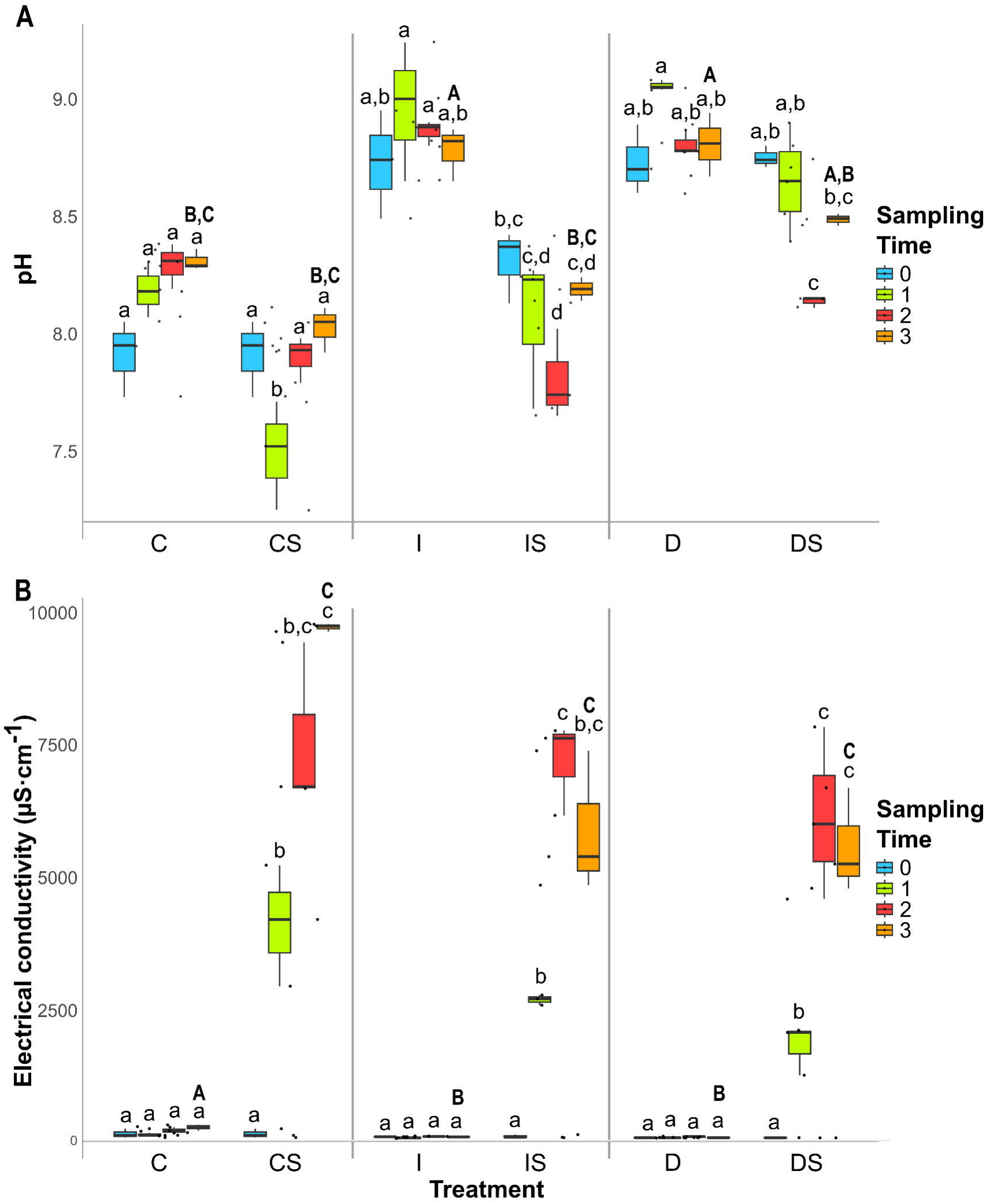
Boxplot shows pH (A) and EC (B) mean values along different sampling times, sample types and treatments. C, I and D stand for bare soil, incipient and developed biocrusts, respectively, all of them watered with H2Od, while CS, IS and DS stand for the same sample types but watered with a 500 mM NaCl solution. Sampling times are indicated by blue (time 0, before the first watering), green (time 1, after first watering), red (time 2, after the second watering), and orange boxes (time 3, after the third watering). Lowercase letters above each box indicate significant differences (p-value < 0.05) between control and saline treatments of each sample type, and capital letters indicate significant differences between all samples and treatments at time 3.

Electrical conductivity showed clear differences between treatments, being significantly higher when watering with the saline solution for all sample types (Figure 1b; Table S1). Concerning EC when watering with distilled water, control samples (C) showed increasing values, but not significant with time (up to ∼ 247.0 µS**·**cm^-1^ at time 3). On the other hand, biocrusts samples showed significant lower values than control samples, i.e. at time 3 incipient biocrusts showed values of ∼70.52 (I) and developed biocrusts of ∼ 56.09 µS**·**cm^-1^ (D; Figure 1b). EC significantly increased after the salinity stress treatment with time in all sample types, especially after the first watering (Figure 1b; Table S1). Then, values were more stable with time, reaching at time 3 average values of 9666, 5832 and 5533 µS**·**cm^-1^ for CS, IS and DS, respectively (Figure 1b). Also, EC values showed a trend after the third watering (time 3; Figure 1b), where it slightly decreased in biocrusts (IS and DS) samples, but increased in control samples (CS) reaching the highest EC value.

### 3.2 Pigments content

Chlorophyll *a* and carotenoids concentration followed a similar pattern (Figure 2a and b). It is noteworthy that any pigment concentrations showed significant differences between bare soil (C and CS) and biocrust samples (I, IS, D and DS) before the experiment started (time 0; Figure 2 and Table S1), which was not expected. Moreover, when the salinity stress treatment was applied on biocrusts samples (IS and DS), chlorophyll *a* and carotenoids concentrations did not decrease significantly with time, but stayed similar for developed biocrusts (DS, time 3; Figure 2a and b) and increased, although without significance, for incipient biocrusts (IS, time 3; Figure 2a and b). The greatest decrease, but again not significant, was found in biocrusts samples at time 1 for all sample types and both treatments (Figures 2a and b).

**Figure 2.**
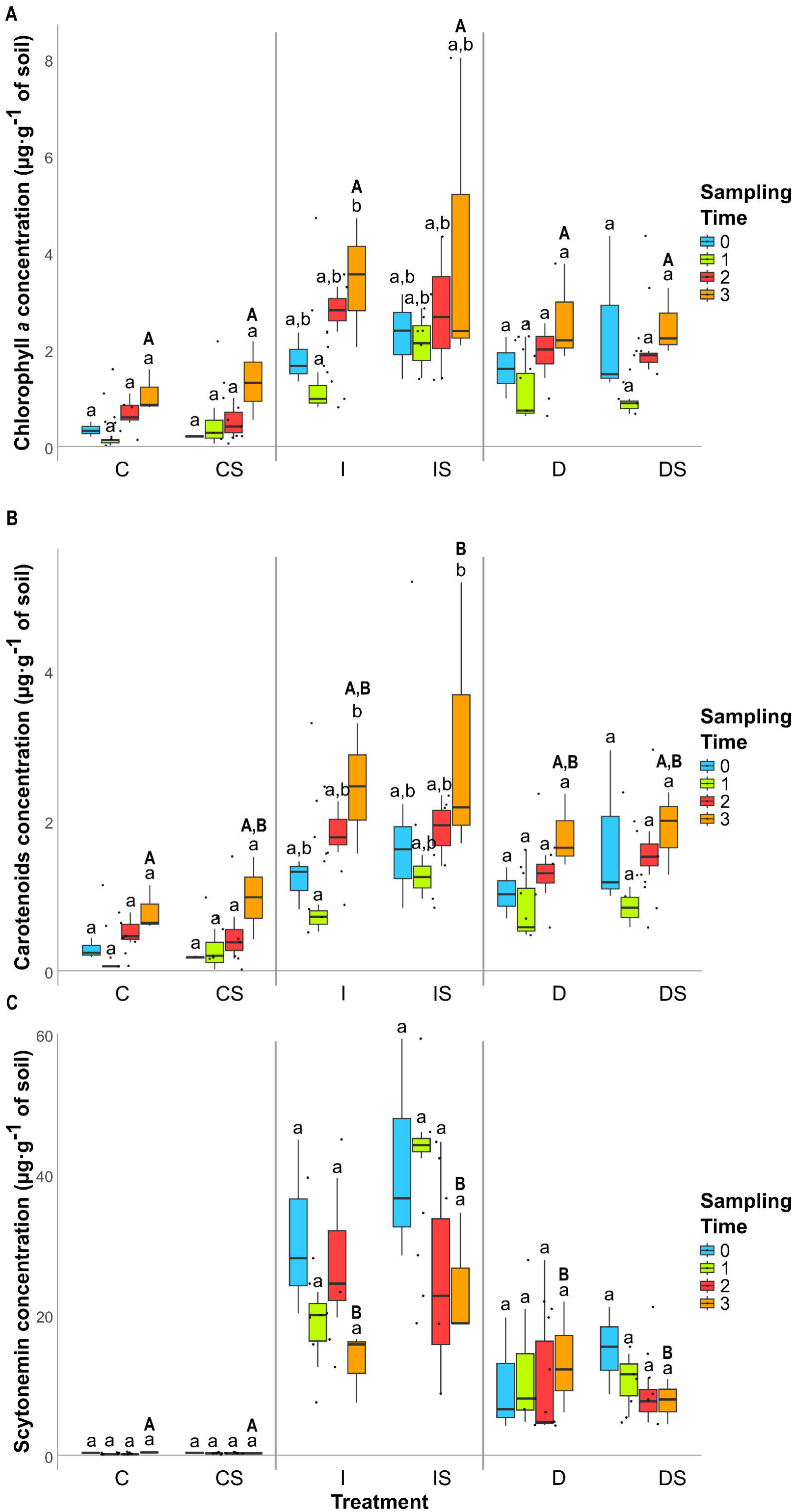
Boxplot shows mean values of the chlorophyll a (A), carotenoids (B) and scytonemin (C) concentration along different sampling times, sample types and treatments. C, I and D stand for bare soil, incipient and developed biocrusts, respectively, all of them watered with H2Od, while CS, IS and DS stand for the same sample types but watered with a 500 mM NaCl solution. Sampling times are indicated by blue (time 0, before the first watering), green (time 1, after first watering), red (time 2, after the second watering), and orange boxes (time 3, after the third watering). Lowercase letters above each box indicate significant differences (p-value < 0.05) between control and saline treatments of each sample type, and capital letters indicate significant differences between all samples and treatments at time 3.

In Figure 2c, we show the values of scytonemin concentration, which were significantly lower in bare soil samples compared with biocrusts under both treatments with time. Bare soil samples under both treatments (C and CS; Figure 2c) followed the expected pattern for scytonemin concentration, showing not significant differences with time or between them, as i.e. at time 3. Incipient biocrusts showed in general higher values than developed ones, but without significance at the end of the experiment (IS and DS at time 3; Figure 2c and Table S1). Finally, the values of scytonemin concentration at the end of the experiment (time 3) were not significantly different in any sample type under the salinity stress treatment compared to the distilled water treatment (Figure 2c).

### 3.3. Composition and diversity of bacterial communities of developed biocrusts

At the end of the experiment (time 3), developed biocrusts under the salinity stress (DS) and distilled water treatment (D) showed a similar bacterial phyla composition (Figure 3). The most abundant phylum was Actinomycetota (∼ 40.6 ± 4.7 % and 44.5 % ± 1.6 % for D and DS treatments, respectively), followed by Chloroflexota (∼ 14.0 ± 2.9 % and 15.0 % ± 3.7 % for D and DS treatments, respectively), Pseudomonadota (∼ 15.0 ± 1.3 % and 10.5 % ± 0.6 % for D and DS treatments, respectively) and Planctomycetota (∼ 12.8 ± 4.1 % and 9.6 % ± 2.3 % for D and DS treatments, respectively). It is noteworthy that the phylum Bacillota shows a higher relative abundance in biocrusts under the saline treatment (∼ 2.5 ± 3.7 %) compared to those under the control treatment where the average relative abundance is < 0.0 % (Figure 3). Interestingly, at genus level, we found that the more abundant one belongs to Bacillota and is found in biocrusts under the salinity stress treatment (*Pseudalkalibacillus*, ∼ 1.2 ± 2.1 %; Figure S3). Due to the high number of non identified taxa at this taxonomic level, assignment was difficult. The two identified most abundant genera were *Rubrobacter* (∼ 20.3 ± 1.6 % and 17.3 % ± 1.8 % for D and DS treatments, respectively) and *Solirubrobacter* (∼ 4.7 ± 1.0 % and 5.4 % ± 1.0 % for D and DS treatments, respectively; Figure S3).

**Figure 3.**
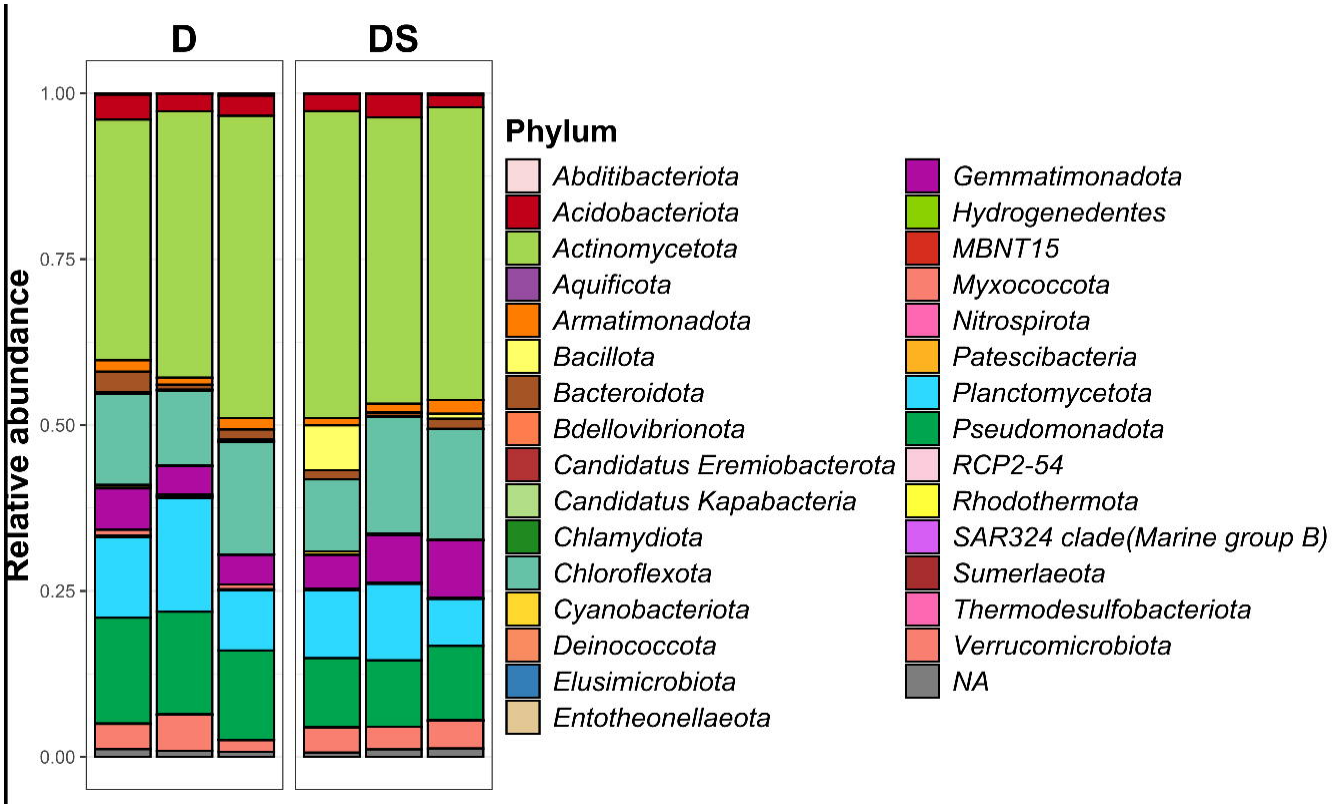
Relative abundance of bacterial phyla in developed biocrusts samples under the distilled water (D) and salinity stress treatment (DS) at time 3.

Because of the ecological implications of cyanobacteria in biocrusts, we analyzed the composition of this group in depth. Figure 4 shows the relative abundance of the different orders and genera found, and the high variability among samples of each treatment. In general, the more abundant order for both treatments was Chroococcidiopsales (∼ 31.1 ± 19.7 % and 42.1 % ± 19.6 % for D and DS treatments, respectively), with *Chroococcidiopsidaceae_XX*, as the more abundant genus inside this order in all samples (Figure 4). The next more abundant order with a taxonomical identification was Coleofasciculales (∼ 21.9 ± 22.1 % and 18.6 % ± 13.4 % for D and DS treatments, respectively), where the genus *Symplocastrum* showed the less variable relative abundance between treatments (∼ 8.5 ± 7.5 % and 8.9 % ± 3.3 % for D and DS treatments, respectively; Figure 4). The rest of orders found were less abundant and classified as Leptolyngbyales, Nostocales, Oculatellales, Oscillatoriales and Vampirovibrionales (Figure 4). In these orders we found some genera which seemed to be more abundant in developed biocrusts under the salnity stress treatment, such as both genera belonging to Leptolyngbyales, *Stenomitos* (∼ 6.6 ± 7.9 % and 0.6 % ± 1.0 % for D and DS treatments, respectively; Figure 4) and *Trichocoleus* (∼ 0.0 ± 0.0 % and 1.2 ± 1.1 % for D and DS treatments, respectively; Figure 4); and *Symphyonema* among Nostocales (∼ 0.3 ± 0.5 % and 6.1 ± 7.2 % for D and DS treatments, respectively; Figure 4). Also, other genera that were only found in one treatment were, under the salinity stress treatment (*Macrochaete*, *Aliterella*, *Oculatella* and *Azorthrix*) and under the control treatment (*Wilmottia*, *Nostoc*, *Fischerella* and *Vampirovibrio*; Figure 4). Lately, two genera that seemed to have a low abundance under the salinity stress treatment were *Pycnacronema* (∼ 11.5 ± 14.2 % and 0.2 ± 0.3 % for D and DS treatments, respectively) and *Microcoleus* (∼ 5.8 ± 10.0 % and 0.4 ± 0.6 % for D and DS treatments, respectively; Figure 4).

**Figure 4.**
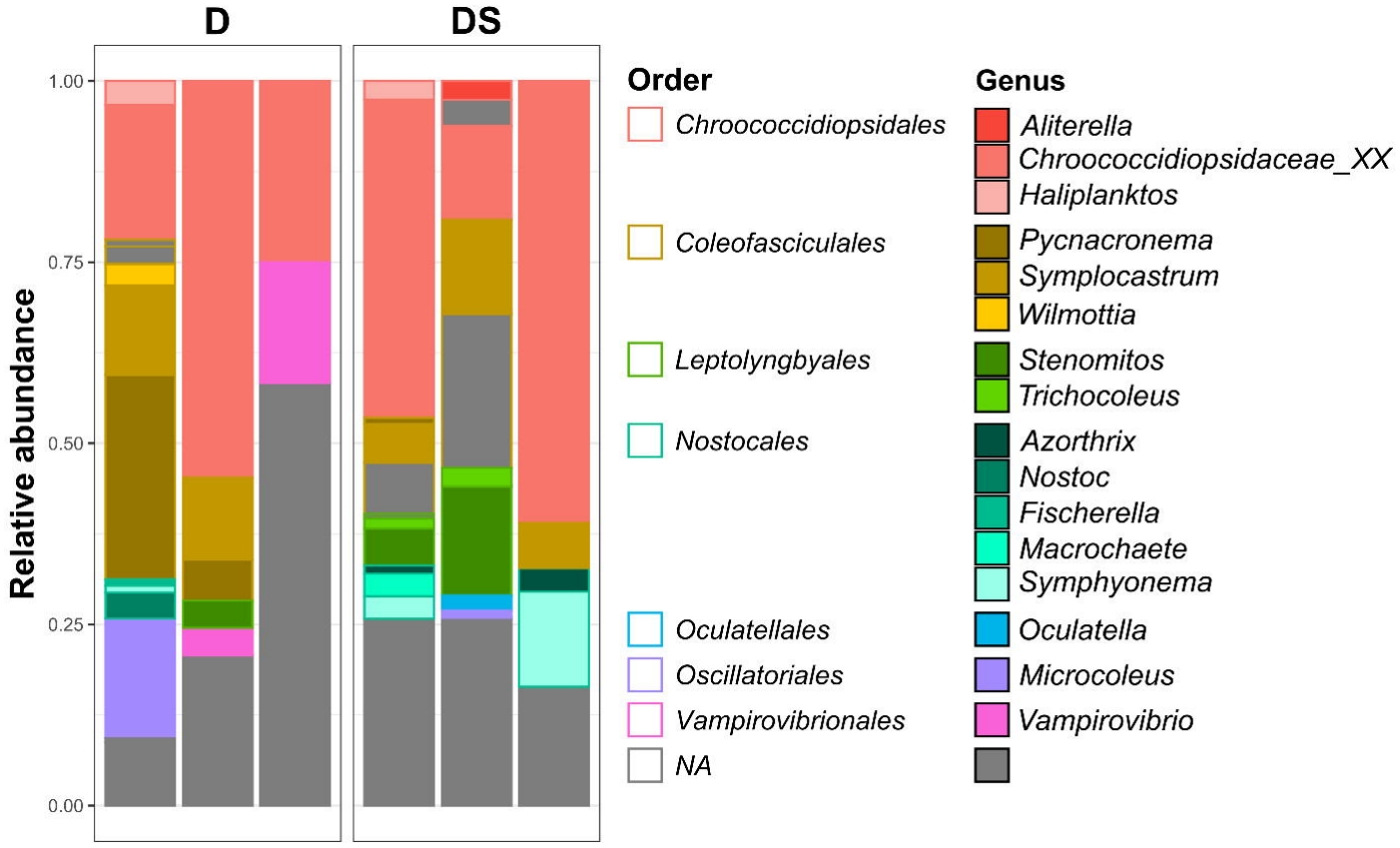
Relative abundance of cyanobacterial orders and genera in developed biocrusts sampled at time 3 under the control (D) and salinity stress (DS) treatments. Orders are indicated by different colors of borders: red (Chroococcidiopsidales), yellow (Coleofasciculales), green (Leptolyngbyales), aquamarine blue (Nostocales), blue (Oculatellales), purple (Oscillatoriales) and pink (Vampirovibrionales). Genera are indicated by filling colors with different intensities.

Concerning alpha-diversity results, after analyzing all indices, no significant differences were found between developed biocrusts under the control and salinity stress treatments (ANOVA, p > 0.05, Figure S4). However, it can be observed that diversity decreases when watering with the saline solution in all cases (Figure S4).

Electrical conductivity and scytonemin concentration at the end of the experiment (time 3) were the environmental variables included in the RDA to analyze their possible correlations with the bacterial community composition at species level (Figure 5). Both variables explained 47.0 % of the variance in the community composition among samples, however the adjusted R-squared accounts only for 11.7 % of the variance. This model is statistically significant (p-value of 0.03) and the only significant variable is the scytonemin concentration (p-value of 0.02). Although, RDA1 axis explained 26.2 % of the model and RDA2 axis explained 20.9 %, they were not significant. In Figure 5, it can be observed that RDA2 axis divides samples watered with the saline solution from those irrigated with distilled water. The arrows length of the environmental variables shows the direction and influence of their effect. Both are almost the same length, explaining almost the same variance percentage 7.65 % (scytonemin concentration) and 6.34 % (EC). Developed biocrusts under the salinity stress treatment correlated positively with an increase in electrical conductivity (*Figure 5*). However, the correlation with scytonemin concentration was not homogeneous between treatments, as on the right side of the RDA1 axis we found two samples under the control treatment and one under the salinity stress treatment (Figure 5).

**Figure 5.**
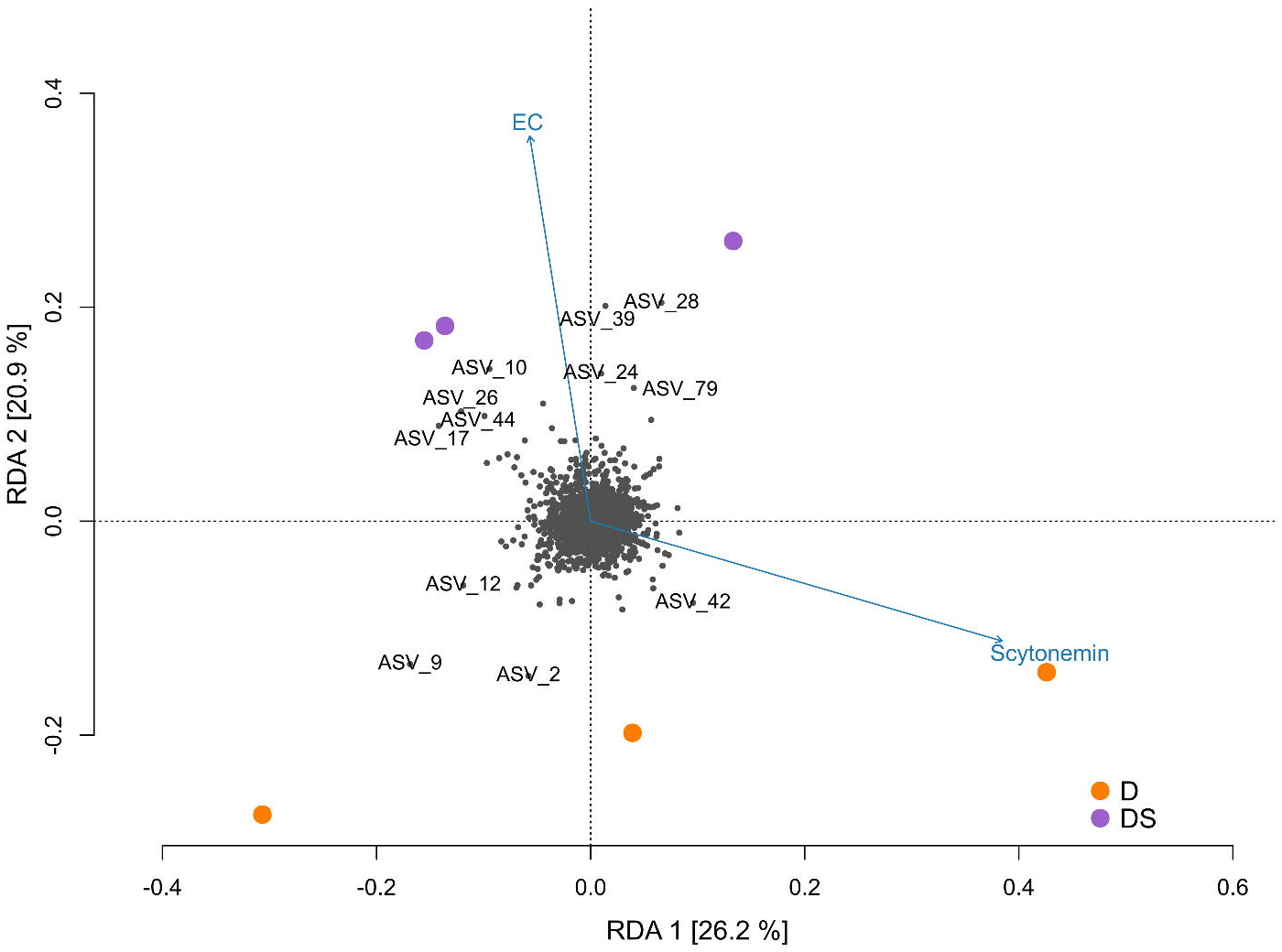
RDA of the bacterial community of developed biocrusts at the end of the experiment watered with the saline solution (DS) and distilled water (D). Environmental variables included in the model, indicated by rows are EC and scytonemin concentration. Also, ASVs location (grey dots) shows how abundant they are in the samples and how associated they are to each environmental variable. ASVs labels shown are those with a distance from the origin of the plot < 0.12

ASV 10 (Actinomycetota phylum, Solirubrobacterales order and 67-14 family) is highly associated to EC and two biocrust samples under the salinity stress treatment (Figure 5). Other three ASVs with a higher distance from the origin of the plot and highly associated with the same two biocrusts under the salinity stress treatment were ASV 17 (Actinomycetota phylum, Acidimicrobiaceae family), ASV 44 (Chloroflexota phylum, Thermomicrobiales family, JG30-KF-CM45 genus) and ASV 26 (Gemmatimonadota phylum, Longimicrobiaceae family; Figure 5). ASV 28 (genus *Pseudalkalibacillus)* and ASV 39 (Bacillaceae family) are positively correlated with the other biocrust sample under the salinity stress treatment and with EC, followed by ASV 79 (Bacillaceae family) and ASV 24 (Gemmatimonadota phylum, Longimicrobiaceae family, YC-ZSS-LKJ147 genus). ASV 42 (Pseudomonadota phylum, Sphingomonadaceae family) is positively correlated with a high scytonemin concentration and negatively correlated with EC, and showed a high abundance in one of the biocrusts under the control treatment. ASV 2 and ASV12 (both identified as *Rubrobacter* genus (Actinomycetota phylum)) and ASV9 (Chloroflexota phylum, Kallotenuales order, AKIW781 family) correlated positively with another biocrust under the control treatment (Figure 5).

## 4. Discussion

### 4.1 Biocrusts buffer the effect of salinization on soil pH and EC

It is well known that biological soil crusts are influenced by global change due to higher temperatures, low rainfall events and land-use intensification. Here, we aim to analyze the effect of one of the main causes of land degradation, soil salinization, on incipient and developed biocrusts from a semiarid region. As expected, initial pH values (time 0; Figure 1a) were lower in bare soil samples compared to incipient and developed biocrusts. This is in accordance with previous studies in the same [30,31] and other drylands sites [32] showing that biocrusts modify soil properties as they develop, such as pH. When increasing soil salinity in the laboratory during three weeks, we found a decreasing trend on soil pH in all samples. This decrease was only significant at time 1 for bare soils (CS, Figure 1a) and at time 2 for both biocrust types (IS and DS; Figure 1a). Afterwards, pH values recovered and reached initial values. Therefore, biocrust communities delayed the decrease of pH values due to the salinity treatment compared to those of bare soils. It is known that microbial communities increase or decrease soil pH depending on their activities, such as N or S cycling and weathering [33].

Electrical conductivity was measured as an indicator of salinity, with soils showing values higher than 4000 µS · cm^-1^ considered saline [34]. Both bare soil samples and biocrusts showed EC values lower than 800 µS · cm^-1^ under the distilled water treatment (Figure 1b), indicating that these are non-saline soils. However, bare soil samples showed significantly higher EC values than biocrusts, as already reported [35]. This is due to the increase of water infiltration in biocrusts [3], which helps leaching soluble salts into deeper layers of the soil profile, diminishing salinity of the upper layers [ 14, 30]. On the other hand, incipient biocrusts also showed higher EC values than developed biocrusts, although not significant (Figure 1b and Table S1), which could indicate that EC decreases with biocrust development. Concerning the effect of watering with the saline solution, EC reached values higher than 4000 µS · cm^-1^ in all samples, therefore the treatment produced saline soil conditions (Figure 1b). Also, the increase of EC values with time was significant in both types of biocrusts (IS and DS; Figure 1b) and, specially, in bare soil samples (CS; Figure 1b). This could be explained by the mentioned role of biocrusts on the soil water balance [5], but also as a consequence of an increase of soluble ions from soil particles, specially in bare soils, after watering [36].

### 4.2 Three weeks under salinity stress did not affect pigments concentrations of biocrusts

Biocrusts are partially composed of photosynthetically active organisms, such as cyanobacteria and lichens, which play an important role in soil surface processes [2]. Besides, chlorophyll *a* is used as an index of biocrust development and state after disturbance [20]. Furthermore, saline soils have been negatively correlated with microbial activity and biomass [37]. Therefore, we expected that chlorophyll *a* concentration would be significantly higher with biocrust development and lower with time after salinization. However, bare soil samples and biocrusts showed the same values before and after both treatments (Table S1), with a not significant decrease in biocrusts at time 1 (Figure 5a). Also, carotenoids concentration showed a similar pattern without differences between treatments for each sample type at the end of the experiment (Figure 5b and Table S1). These not significant results could be explained by the high variability of data, which could be due to the spatial heterogeneity of biocrusts. This might be solved by quantifying pigments through spectral response analyses [20] in future studies. Considering the pattern that we observed where their concentration in biocrusts decreased at time 1 but recovered initial values after time 2 (Figure 5a and b), it could be related with the time that organisms need to activate resistance mechanisms against abiotic stress.

The photoprotective pigment scytonemin did show significant higher concentration values in biocrusts compared to bare soils (Figure 5c), as expected. Besides, incipient biocrusts showed higher values at the end of the experiment than developed biocrusts, although without significance (Figure 5c). This would be in accordance with previous studies showing the highest concentrations in mid-successional biocrusts [38], because they are usually dominated by cyanobacteria [27]. Concerning the concentrations after three weeks under the salt stress treatment, they were not significantly higher than their counterparts under the control treatment (Figure 5c). We expected the concentration to increase after salinity stress, because it has been shown that its production can be triggered by other abiotic stress factors than UV radiation, such as salt stress or desiccation [21, 38]. Maybe, after a longer exposure to salinity stress or combined with other factors, such as an increasing irradiance, we might find higher scytonemin concentrations.

### 4.3 Diversity of bacterial communities in developed biocrusts are influenced by salinization

Soil salinization affects bacterial communities due to abiotic stress. Increasing salinity elevates electrical conductivity and pH [13,15], factors that influence soil bacterial communities [37]. Salinity also diminishes soil organic matter and impacts nutrients metabolism, such as N and P [39]. Concerning biocrusts, it has been already shown that soil salinity can affect their bacterial community composition [13]. However, in our study the bacterial community composition of developed biocrusts after three weeks under salinity stress was similar to those under the control treatment, with only slight differences. At phyla level (Figure 3), we found under both treatments a community dominated by Actinomycetota, Chloroflexota, Planctomycetota and Pseudomonadota, which are usually abundant in biocrusts [30, 40]. The most abundant genera were *Rubrobacter* and *Solirubrobacter* (Figure S3), both belonging to Actinomycetota and, as in our study, already found in typical biocrusts [41] and under high salinity levels [41]. Also, it is known that Actinomycetota increases with salinity level in biocrusts, while the other phyla mentioned decrease [13], however we did not find this trend. This could be due to a too short period of time of incubation under salinity stress or the fact that we are sequencing environmental DNA (eDNA) which last in soils after microorganisms die [42]. On the other hand, the Bacillota phylum showed an increase of its relative abundance after salt stress (Figure 3), which aligns with previous studies [13, 22] and its known resistance to environmental stress by, i.e., producing endospores. Interestingly, the more abundant genus within this phylum was *Pseudalkalibacillus,* previously found in hypersaline lakes and soils [43]. It was recently separated from the genus *Peribacillus* [43], which was isolated from biocrusts in the same province and that has many resistance stress properties [44]. It is also noticeable that the phyla Acidobacteria and Bacteroidota had a low relative abundance (Figure 3) compared to the typical composition of biocrusts [40]. Besides, Bacteroidota had been previously found to increase its abundance under salinity stress [13]. Bacterial communities in biocrusts can vary due to succession [31], climate [7] and abiotic stress [8], therefore we cannot generalize their composition as many factors influence them and thus, its variation is also expected.

Cyanobacteria are key photoautotrophs of biocrusts playing important ecosystem functions [5, 6]. It is noteworthy that the relative abundance of this phylum is low compared to other studies [40]. It could be explained by the already found lower abundance of cyanobacteria in developed biocrusts with lichens in our study site [30]. Because the sequencing was made with bacterial primers, the identification of the cyanobacterial taxa was not accurate, which explains the high variability among replicates of the same treatment (Figure 4) and the difference of community composition compared to previous works in the same study site and biocrust type [8]. With this in mind, the more abundant genus in general was *Chroococcidiopsis* under both treatments, which withstand desiccation and hypersaline environments [45]. The order Coleofasciculales also showed a high abundance in all biocrusts (Figure 4), with *Symplocastrum* as the genus with a less variable relative abundance between treatments, while *Pycnacronema* showed a lower relative abundance after salinity stress (Figure 4), which aligns with previous studies on biocrusts [13]. However, *Pycnacronema* had been previously found on the shore of saline lakes [46], thus, at least some species of this genus must be salt resistant. The other genus found with a lower relative abundance after salinity stress was *Microcoleus* (Figure 4), which is in accordance with previous works showing its low tolerance to salinity [47], although opposite results were also found in biocrusts under high salinity levels [13]. On the other hand, *Stenomitos* (previously *Leptolyngbya*) and *Trichocoleus*, both belonging to Leptolyngbyales, showed an increase in abundance after salinity stress (Figure 4). Both had been already found to increase in abundance with land degradation and more incipient states of biocrusts [8], which would be expected to happen after such an increase of abiotic stress. However, *Stenomitos* had been found to have a low tolerance to salinity [21], therefore its presence could be explained by eDNA released after cell death. Finally, we found that *Nostoc*, a common genus in this study site and employed for biocrust restoration after degradation [20], was not found in any biocrust after the salinity stress treatment (Figure 4). Its salt-tolerance should be analyzed before using it to inoculate degraded soils due to salinization.

It is known that soil alpha-diversity decreases as salinity increases, also in biocrusts [22, 41], due to the effect of osmotic stress on microbial activity and survival. We also found that alpha-diversity was lower under salt stress, although not significant (Figure S4). Biocrust diversity is one of the main drivers of drylands soil multifunctionality [48]. Therefore, soil salinization would lead to a decrease of alpha-diversity on biocrusts which would affect the ecosystem functions they provide, such as those related with soil hydrology and fertility [35].

Concerning beta-diversity, taking into account the analysis limitations because of the low number of samples sequenced (n = 6), we obtained a significant RDA model including two variables (EC and scytonemin concentration; Figure 5). We found that bacterial communities of developed biocrusts separated along the RDA2 axis due to the salinity treatment (Figure 5), as previously shown by [13]. However, the two variables included in the model explained < 20 % of the variance, being the scytonemin concentration the only one significant. This variable correlated with two samples belonging to the control treatment, specially one of them, and another sample under the salinity treatment, as the three of them clustered on the right side of the RDA1 axis (Figure 5). This aligns with the scytonemin concentration results, where we had not found significant differences between treatments at the end of the experiment (Figure 5c). We expected that a high scytonemin concentration would correlate with cyanobacterial species, as they produce this UV-screening pigment. However, the bacteria that more correlated with a high scytonemin concentration belonged to the Proteobacteria phylum (ASV 42; Figure 5). These could be explained because this phylum is the most abundant within the cyanosphere of most cyanobacteria [49] and thus, they might have an indirect and positive correlation with scytonemin concentration. On the other hand, samples under the salinity stress treatment correlated positively with EC (Figure 5), which was significantly higher than in control samples at the end of the experiment (Figure 1b). Although we expected pH to play an important role shaping bacterial communities, as previously shown [13], it was removed from the RDA model because of its colineality with EC. In any case, this model points out that an increase of salinization in developed biocrusts would affect their bacterial community structure. Specifically, we found that the bacteria associated with samples with high EC values, and thus under salinity stress, belonged to the phyla Actinomycetota, Chloroflexota, Gemmatimonadota and Bacillota (Figure 5). The already mentioned stress-resistant genus *Pseudalkalibacillus* (ASV 28; Figure 5) showed a high correlation with EC. Thus, it could be a good candidate to develop inoculants to restore degraded soils due to salinization by biocrust induction [24].

### 4.4 Future prospects

Even though this experiment lasted only 3 weeks, some effects due to salinity stress could be seen. Soil salinization can alter water dynamics and nutrients solubility, having a huge impact on agriculture, environmental health and socioeconomic development [10]. These impacts would be more pronounced in drylands due to climatic conditions. The alteration of biocrusts properties and functionality could lead to a decrease of water infiltration and soluble salts leaching to deeper layers [50], which together with higher evaporation rates, would increase salinity in upper layers [50]. This could influence biocrusts establishment processes and thereby, vegetation development. A deeper understanding of the consequences of salinization in biocrusts is necessary. Future studies should include a higher number of replicates, longer incubation time under salinity stress and functional analyses.

## 5. Conclusions

This study is one of the few works available analyzing the increase of salinity on biocrust communities from a semiarid region. Here, we show that biocrusts buffered the increase of pH and electrical conductivity after three-weeks of salinity stress treatment compared to bare soils. At the same time, their pigments contents were not affected by salinity, because the incubation period was too short or their resistance mechanisms protected them. Also, bacterial communities of developed biocrusts maintained their composition, with some taxa correlating with high electrical conductivity values and possibly showing salt-resistant properties that should be further studied. The diversity and structure of these communities was also affected by salinity, although results should be backed by more robust studies. To sum up, our study aligns with previous ones showing that salinization can affect biocrust properties and functions, and therefore, dryland ecosystems, where they play key roles.

## Author contributions

PRR and BRR designed the research; BRR collected samples; PRR performed the investigation; PRR and BRR analyzed data; BRR obtained funding; PRR wrote the original draft and BRR revised and contributed to the manuscript.

## Acknowledgements

This work was supported by PPIT-FEDER-I.1 of the University of Seville and the project PID2024-160601NB-I00, funded by MICIU/AEI/ 10.13039/501100011033 and by ERDF/EU. BRR was supported by the Junta de Andalucía (PAIDI-DOCTOR 21_00571). We would also like to thank: (i) the Research, Technology, and Innovation Center of the University of Seville (CITIUS) for providing facilities and equipment; and (ii) the research group RNM-927 (Ecohydrology and drylands restoration) at the University of Almería for their help during sampling.

## Notes

### Competing Interest Statement

The authors have declared no competing interest.

