## Supplementary material for "Dryland biocrusts buffer salinization effects on physicochemical soil properties but not on bacterial communities": Supplementary Material.pdf

* Co-corresponding authors: bea.ron.ram@gmail.com and patriciadelosr@gmail.com

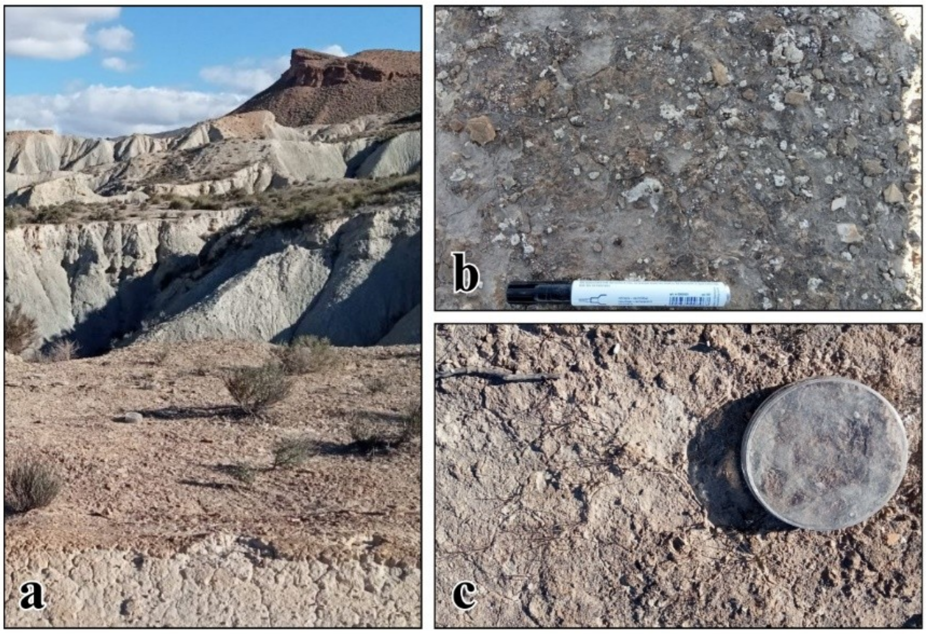


**Figure S1.** a) El Cautivo Experimental Site (Tabernas Desert, Almería province), b) Developed biocrusts and c) Incipient biocrusts.

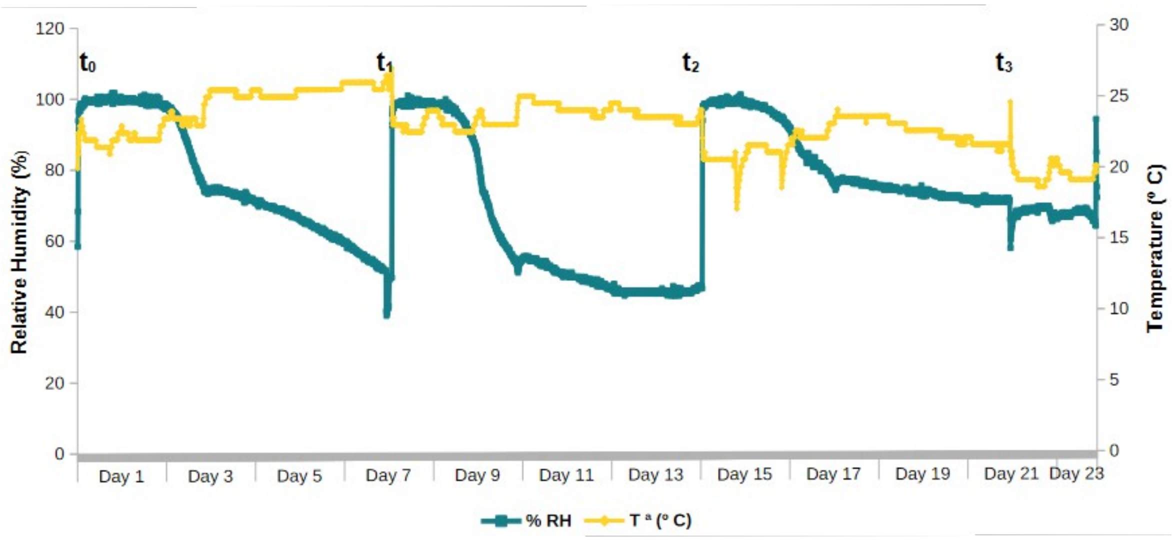


**Figure S2.** Diagram of wetting and drying cycles and temperature measured by a DS1923 iButton hygrochron logger placed one of the incipient biocrust samples under salinity stress treatment. The left Y axis indicates the relative humidity (%) and the right Y axis, the temperature (º C). Each value is a measurement taken every 10 minutes since the beginning of the experiment until the end. Sampling points are indicated by $t_0$ (before first watering), and $t_1$, $t_2$ and $t_3$ (weekly once samples are dry before each successive watering).

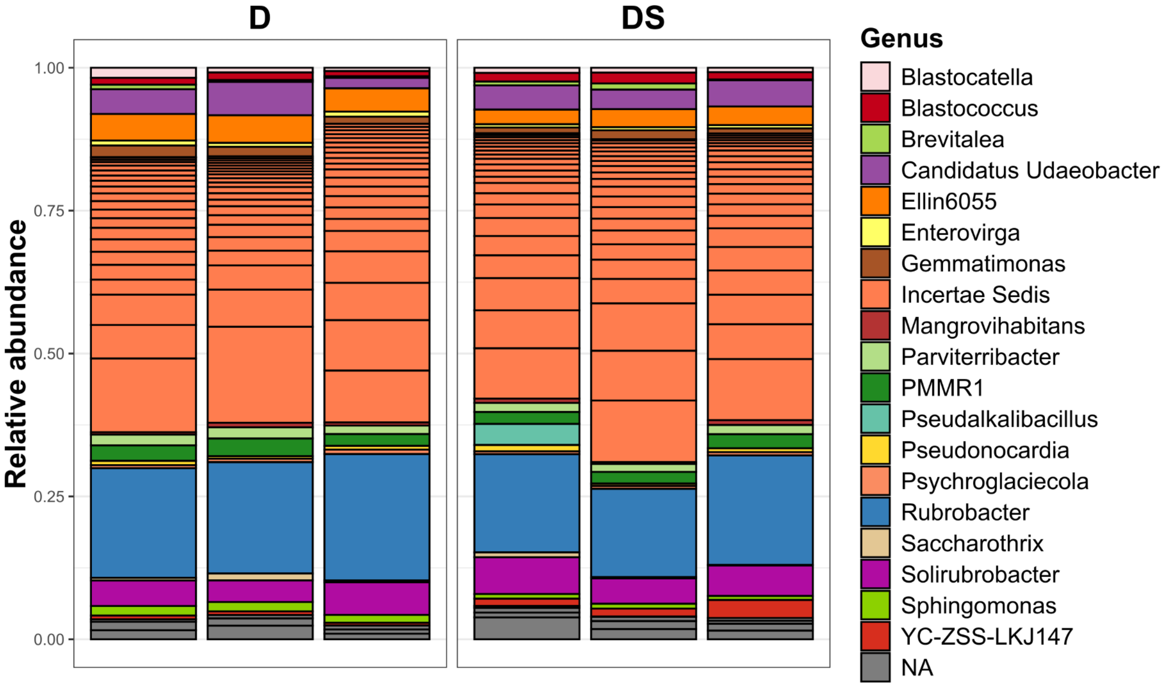


**Figure S3.** Relative abundance of the top 20 bacterial genera in developed biocrusts samples under the distilled water (D) and salinity stress treatment (DS) at time 3.

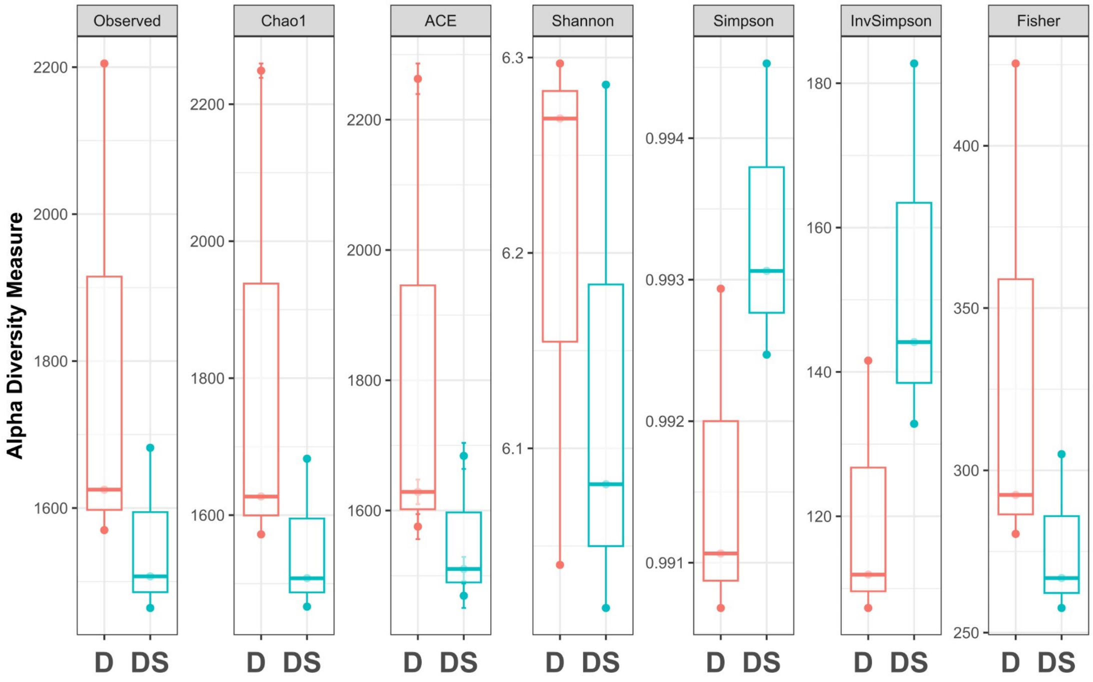


**Figure S4.** Alpha diversity indices of bacterial communities in developed biocrust samples under the distilled water (D) and salinity stress treatment (DS) at time 3.

**Table S1.** Results after applying an Estimated Marginal Means post-hoc test with a Tukey adjust to determine pairwise comparisons between sample types, treatments and time points for all physicochemical variables. For each variable, groups sharing at least one letter are not significantly different.

| Sample type | Treatment | Time | pH | CE | Chlorophyll *a* concentration | Carotenoids concentration | Scytonemin concentration |
| --- | --- | --- | --- | --- | --- | --- | --- |
| Bare soil | Control | 0 | abc | abc | abc | abc | a |
| Bare soil | Control | 1 | bcde | abc | a | a | a |
| Bare soil | Control | 2 | bcdef | bc | abcde | abcd | a |
| Bare soil | Control | 3 | cdefg | c | abcdefg | abcde | a |
| Bare soil | Salinity | 0 | abc | abc | ab | ab | a |
| Bare soil | Salinity | 1 | a | def | abc | ab | a |
| Bare soil | Salinity | 2 | abc | fg | abcd | abcd | a |
| Bare soil | Salinity | 3 | bcd | g | abcdefg | abcdef | a |
| Incipient biocrust | Control | 0 | fghi | a | abcdefg | bcdef | bcd |
| Incipient biocrust | Control | 1 | hi | a | abcdf | abcd | bcd |
| Incipient biocrust | Control | 2 | hi | a | defg | def | bcd |
| Incipient biocrust | Control | 3 | fghi | ab | eg | ef | bcd |
| Incipient biocrust | Salinity | 0 | cdefg | a | bcdefg | cdef | bcd |
| Incipient biocrust | Salinity | 1 | bcd | de | cdefg | bcdef | bcd |
| Incipient biocrust | Salinity | 2 | ab | efg | defg | def | cd |
| Incipient biocrust | Salinity | 3 | bcde | fg | fg | f | d |
| Developed biocrust | Control | 0 | fghi | a | abcdefg | abcdef | bc |
| Developed biocrust | Control | 1 | i | a | abcdefg | abcde | bc |
| Developed biocrust | Control | 2 | ghi | a | bcdefg | bcdef | bcd |
| Developed biocrust | Control | 3 | ghi | a | cdefg | def | bcd |
| Developed biocrust | Salinity | 0 | fghi | a | bcdefg | cdef | b |
| Developed biocrust | Salinity | 1 | efghi | d | abcdefg | abcde | b |
| Developed biocrust | Salinity | 2 | bcd | efg | abcdefg | cdef | bcd |
| Developed biocrust | Salinity | 3 | defgh | efg | cdefg | def | bcd |
